# Model-predicted short-chain fatty acid production in response to medium composition and hydrogen availability in *Xylanibacter ruminicola*

**DOI:** 10.64898/2026.12.11.772514

**Authors:** Sam Bonhof, William T. Scott, Maria Suarez-Diez, Henk J. van Lingen

**Affiliations:** Laboratory of Systems & Synthetic Biology, Wageningen University & Research, Stippeneng 4, Wageningen, 6708 WE, The Netherlands; Department of Agricultural & Biological Engineering, Purdue University, 225 South University Street, West Lafayette, 47907, IN, United States; UNLOCK Large Scale Infrastructure for Microbial Communities, Wageningen University & Research and Delft University of Technology, The Netherlands; Department of Animal Biosciences, University of Guelph, 50 Stone Road East, Guelph, N1G 2W1, ON, Canada

**Keywords:** Flux-balance analysis, Constraint-based modeling, Biomass, Rumen, Volatile fatty acid, Genome-scale metabolic model, Prevotella

## Abstract

Anaerobic microbial fermentation in the bovine rumen utilizing carbohydrates and amino acids produces short-chain fatty acids (SCFA), primarily acetate, propionate and butyrate. Each SCFA production pathway is associated with a specific H_2_ yield. Previous dynamic models have focused on mechanistic aspects of physiology in the ruminal system, but fermentation has not been evaluated using metabolic models that represent the contribution and entire genomic ability of single microbes. This study uses a genome-scale metabolic model of the *Xylanibacter ruminicola* predominant ruminal bacterium to evaluate SCFA production in response to various substrate media and at various H_2_ secretion constraints. A genome assembly of *X. ruminicola* (GCA_018389405.1) and available gene annotations (BiGG and KEGG databases) were used for genome-scale metabolic model construction using the the python-based CarveMe tool. Model reconstruction was followed by various curation steps that included removal of duplicate and redundant reactions, the addition of an ATP maintenance reaction, and checking stoichiometric consistency, mass balance, charge balance and metabolite connectivity. An initial growth medium that included mixed carbohydrates, amino acids, nitrite and phosphate was taken from a previous *X. ruminicola* genome-scale metabolic model study. Substrate media including only glucose, arabinose, glucan and galactose as glycolytic carbohydrates contributed to relatively high microbial growth rates and acetate secretion, whereas xylose did not contribute to these two metabolic fates. Moreover, the inclusion of either glutamine, glutamate or succinate in the growth medium was essential for propionate production. Genome-scale metabolic model simulations also indicated that acetate and butyrate production rather than propionate production, are controlled by constrained H_2_ secretion. The present *X. ruminicola* model simulations, which investigate the employment of SCFA-producing metabolic pathways in response to substrate uptake and constrained H_2_ secretion, demonstrate the potential of genome-scale metabolic modeling for improved understanding of rumen fermentation and the contribution of individual species.

## 1 Introduction

Ruminal polysaccharide hydrolysis yields sugar monomers such as glucose, which are predominantly fermented along pathways producing short-chain fatty acids (SCFA) that include acetate, propionate and butyrate. These SCFA are absorbed across the rumen wall and contribute to approximately 70% of the energy requirements of cattle and other ruminants (Bergman 1990), with acetate and butyrate providing lipogenic energy and propionate providing glucogenic energy. The production of SCFA also yields H_2_, which is considered a key controlling metabolite of the various carbohydrate fermentation pathways in the bovine rumen (Ungerfeld 2020). Increased partial pressure of H_2_ in the rumen will stimulate pathways that produce propionate and to a lesser extent butyrate at the expense of pathways that produce acetate giving rise to the most H_2_ production. This shift in pathway utilization in response to glucose input and H_2_ partial pressure has been evaluated using thermodynamic principles (Van Lingen et al. 2016) and has been investigated through mechanistic modeling frameworks (Van Lingen et al. 2019). In addition, in vivo evaluation of postprandial profiles of rumen metabolites indicated a sharp peak in H_2_ release in response to feeding, followed by an increased proportion of propionate at the expense of acetate (Van Lingen et al. 2017). Besides H_2_ partial pressure, substrate supply may are also considered drivers of hydrolyzed polysaccharides toward specific SCFA. Ruminants fed more rapidly degradable carbohydrates had increased ruminal propionate concentrations at the expense of acetate concentrations (Van Houtert 1993). Furthermore, a shift from ruminal propionate to acetate was observed in cows when the fiber source fed changed from timothy hay to beet pulp, and a shift from butyrate to propionate when the starch source changed from barley to corn (Beckett et al. 2021). Finally, using data from 182 diets in 47 in vivo experiment, proportions of acetate, propionate and butyrate were predicted in response to fermentable carbohydrate fractions including pectins, starch, hemicellulose, cellulose and proteins inputs (Bannink et al. 2006).

Across the various studies that have evaluated SCFA proportions in response to feed substrate input or ruminal H_2_ partial pressure as a controller of the associated metabolic pathways, the rumen environment is commonly considered as one universe system (e.g. Van Lingen et al. 2019). However, the rumen harbors a microbial community that includes an abundance of species belonging to genera such as *Ruminococci, Prevotella, Xylanibacter* and *Butyrivibrio* (Henderson et al. 2015). Breaking down the rumen microbial community to individual species could enhance our understanding of mechanisms that control the various pathways. *Xylanibacter ruminicola* is a species worth investigating due to its predominance in the rumen and its distinct physiological feature of employing acetate-, propionate- and butyrate-producing pathways (Marounek and Dušková 1999; Esquivel-Elizondo et al. 2017; Mahoney-Kurpe et al. 2024). Genome-scale models provide networks of metabolic conversions based on the annotated genomes of microbial species thereby enhancing our understanding of such a physiological features occurring in the rumen (Thiele and Palsson 2010; Fang et al. 2020). These models require substrate inputs that are metabolized to end products along these pathways related to objective functions that may optimize microbial biomass. Genome-scale model development for microbial species has not only been established for biotechnological applications such as those replacing the petrochemical industry (Benito-Vaquerizo et al. 2022), but also for increased understanding of digestive physiology in the colon in relation to human health (Van der Ark et al. 2017), and even the response of rumen bacteria to viral phages (Islam et al. 2019). Hence, genome-scale metabolic model simulations of rumen microbial species may provide answers to research questions such as short-chain fatty acid production in response to polysaccharide substrate input and constrained H_2_ secretion. The objective is to evaluate microbial growth and SCFA production for various defined substrate media and at variousH_2_ secretion rates using a *X. ruminicola* genome-scale metabolic model.

## 2 Methods

### 2.1 Reconstruction of a genome-scale metabolic model

The anaerobic bacterium *X. ruminicola* is among the most predominant microbes in the rumen (Henderson et al. 2015) and has the ability to produce all three major SCFA (viz. acetate, propionate and butyrate; Betancur-Murillo et al. 2022). Therefore, this bacterium is well suited to study the effect H_2_ secretion has on the production of these three SCFA. Although a *X. ruminicola* genome-scale metabolic model (GEM) had been developed previously (Islam et al. 2019), we developed a new GEM based on recent updates incorporated in the annotated genome of *X. ruminicola* to deliver more accurate model outputs. A genome assembly of *X. ruminicola* (GCA_018389405.1) was downloaded from the GenBank assembly database as a protein FASTA file. This genome assembly file was used for reconstruction of the new GEM, in accordance with reproducibility guidelines (Anton et al. 2023), using the python-based CarveMe tool version 1.5.1 (Machado et al. 2018), which generates the model file in SBML format. CarveMe processes every gene and their associated reactions catalyzed by these genes present in databases such as the BiGG or KEGG (Kanehisa and Goto 2000; King et al. 2016). The CarveMe automatic gap-filling feature, which adds reactions to a GEM, was used to ensure the GEM had the ability to produce microbial growth on a certain medium (Karp et al. 2018). However, this gap-filling run did not identify any gaps in the model reconstruction and no reactions were added. Due to the lack of a biomass equation for *X. ruminicola*, the biomass reaction of the new GEM was adapted from the standard biomass reactions of *Escherichia coli* in the BiGG database (King et al. 2016).

The reaction directionalities in the SBML file were determined by manually checking thermodynamic reversibilities using eQuilibrator version 3.0 (Beber and Noor 2022). eQuilibrator evaluates the change in Gibbs energy of a reaction by Δ_r_*G’_m_* = Δ_r_*G^o^’_m_* + *RT* ln *Q*, with Δ_r_*G^o^’_m_* the standard reaction Gibbs energy change, *R* the gas constant (8.31 J mol*^−^*^1^K*^−^*^1^), *T* the temperature in the rumen (312 K), and *Q* the reaction quotient of product of reactant concentrations for which all metabolites involved were set at a concentration of 1 mM, the ionic strength and the control of magnesium ion (pMg) were set at standard values of 0.25 M and 3.0, respectively, and pH was assumed 6.5 for the extracellular rumen environment. Reactions with Δ_r_*G’_m_ <*-30 kJ mol^-1^ were constrained to the forward direction, reactions with Δ_r_*G’_m_ >* 30 kJ mol^-1^ were constrained to the reverse direction, and reactions with -30 *<* Δ_r_*G’_m_ <* 30 kJ mol^-1^ were considered reversible (Benito-Vaquerizo et al. 2022). If no Δ*_r_G’_m_* value could be obtained from eQuilibrator for a specific reaction, the reversibility for that reaction was taken from other models in the BiGG database (King et al. 2016). In addition, duplicate reactions were deleted after which an ATP maintenance reaction was added to the model. The final step of the reconstruction of the new *X. ruminicola* GEM involved testing of the model quality using MEMOTE version 0.13.0 (Lieven et al. 2020). MEMOTE is a software package that evaluates the stoichiometric consistency, mass balance, charge balance, metabolite connectivity and annotations of a GEM. The charge balance of unbalanced reactions was fixed following the MEMOTE report. Furthermore, a FROG analysis (Raman et al. 2024) was run to assess the model quality and reproducibility. MEMOTE and FROG analysis files, together with the Metabolic Accuracy Check and Analysis Workflow (MACAW; Moyer et al. 2025), are available through the Gitlab repository. As *Prevotella ruminicola* was reclassified to *Xylanibacter ruminicola* relatively recently (Hitch et al. 2022), we built initial versions of the model using the previous scientific name, which appears in some files belonging to the present model study.

### 2.2 Model medium compositions

Defining a model medium for a GEM of the ruminal bacterium *X. ruminicola* may be more difficult than for a bioreactor set-up, because variation of the chemical composition in the rumen includes within-day and postprandial dynamics, type of feed used, and the microbial composition (Marinos et al. 2020). We adopted the medium used for the previous *X. ruminicola* GEM by Islam et al. (2019) who determined nutrient uptake flux values (mmol *g*_DW_^-1^ *h^−^*^1^) from their percentage of feed composition. The nutrients in this medium were subsequently mapped to their respective identifiers in the *X. ruminicola* GEM. This model medium included glucose, arabinose, xylose, glucan and galactose, all 20 amino acids except aspartate, tryptophan and proline, various minerals and inorganic compounds such as sulfate, phosphate, urea and a H^+^ uptake flux which was not explicitly related to rumen pH. Furthermore, nitrite (NO_2_^-^) uptake was not explicitly represented in the medium by (Islam et al. 2019), but set at 1 mmol *g*_DW_^-1^ *h^−^*^1^ herein in order to enable in silico growth of *X. ruminicola*. Periplasmic nitrite was reduced to ammonia by accepting electrons for the cytoplasmic oxidation of menaquinol into menaquinon, with menaquinol being part of the biomass equation. The initial growth medium was also used for analyzing the sensitivity of the constructed biomass synthesis reaction of *X. ruminicola* in response to ATP required for maintenance, which is included as an hydrolysis reaction. These ATP maintenance requirements were considered the range from 1.5 to 3.0 mmol *g*_DW_^-1^ *h^−^*^1^ based on a maintenance coefficient of 0.135 g glucose *g*_DW_^-1^ *h^−^*^1^ (Russell and Baldwin 1979) and assuming 2-4 ATP equivalents produced produced per equivalent of glucose. Hence, a sensitivity analysis was performed by increasing ATP maintenance requirements of 0.0 to 5.0 mmol *g*_DW_^-1^*h^−^*^1^. ATP maintenance requirements for all other optimizations were set at 1.5 mmol ATP *g*_DW_^-1^. Thereafter, to assess if nutrients in the initial medium were essential, microbial growth was optimized while sequentially decreasing nitrite, urea, all amino acids, glucose, all carbohydrates and phosphate in steps of 5% relative to their initial values.

A collection of medium compositions were considered for evaluating the effects of carbohydrates and amino acids on SCFA production when optimizing microbial growth. Model optimization was performed using i) the initial medium that included mixed carbohydrates and amino acids; then, minimized medium compositions were used in which ii) glutamine and glutamate were deleted, iii) all amino acids were deleted except for glutamine, iv) all amino acids were deleted while retaining the carbohydrates and adding succinate, v) all amino acids were deleted while retaining the carbohydrates, vi) all carbohydrates were deleted while retaining all amino acids, and vii) all carbohydrates and amino acids were deleted except for alanine and glutamine (Table 1A). Amino acid uptake fluxes in medium compositions i, iii, vi and vii were adjusted such that they were isonitrogenous across the various substrate compositions as shown in Eq. 1:

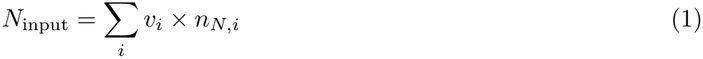

**Table 1.** Growth media for flux balance analyses evaluating A) mixed carbohydrates (CHO) and succinate and amino acid components including alanine (Ala), glutamine (Gln), glutamate (Glu) and the remaining 14 amino acids (AA), and B) single carbohydrates components.

| Simulation | Glucose | Xylose | Arabinose | Galactose | Glucan | Succinate | AA | Ala | Gln | Glu |
|---|---|---|---|---|---|---|---|---|---|---|
| A) Mixed carbohydrates vs. succinate and amino acid components |  |  |  |  |  |  |  |  |  |  |
| i) CHO+AA (Initial) | ✓ | ✓ | ✓ | ✓ | ✓ |  | ✓ | ✓ | ✓ | ✓ |
| ii) CHO+AA-Gln-Glu | ✓ | ✓ | ✓ | ✓ | ✓ |  | ✓ | ✓ |  |  |
| iii) CHO+Gln | ✓ | ✓ | ✓ | ✓ | ✓ |  |  |  | ✓ |  |
| iv) CHO+Succinate | ✓ | ✓ | ✓ | ✓ | ✓ | ✓ |  |  |  |  |
| v) CHO | ✓ | ✓ | ✓ | ✓ | ✓ |  |  |  |  |  |
| vi) AA |  |  |  |  |  |  | ✓ | ✓ | ✓ | ✓ |
| vii) Ala+Gln |  |  |  |  |  |  |  | ✓ | ✓ |  |
| B) Carbohydrate components |  |  |  |  |  |  |  |  |  |  |
| viii) Glucose | ✓ |  |  |  |  |  | ✓ | ✓ | ✓ | ✓ |
| ix) Xylose |  | ✓ |  |  |  |  | ✓ | ✓ | ✓ | ✓ |
| x) Arabinose |  |  | ✓ |  |  |  | ✓ | ✓ | ✓ | ✓ |
| xi) Galactose |  |  |  | ✓ |  |  | ✓ | ✓ | ✓ | ✓ |
| xii) Glucan |  |  |  |  | ✓ |  | ✓ | ✓ | ✓ | ✓ |

where *N*_input_ is the nitrogen input from amino acids, *v_i_* is the uptake flux of amino acid *i* and *n_N,i_* is the number of nitrogen atoms in that amino acid. In addition to these seven medium compositions, five other medium compositions were evaluated that retained the initial amino acid composition, but included only one of the five carbohydrates, which were viii) glucose, ix) arabinose, x) xylose, xi) glucan and xii) galactose substrates (Table 1B) using the same carbohydrate mole-mass balance according to Eq. 2:

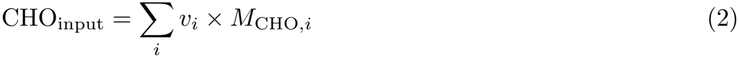

where *N*_input_ is the total carbohydrate input of the medium, *v_i_* is the uptake flux of carbohydrate *i*, *M*_CHO*,i*_ is the molar mass represented by carbohydrate *i*. Detailed nutrient uptake fluxes for all twelve media are provided in Supplementary File S1.

### 2.3 Flux balance analysis

Flux balance analysis (FBA) model simulations were performed using biomass as objective function. FBA is a constraint-based modeling technique that optimizes the flow of metabolites through various reactions of the metabolic network relative to the optimized objective function of the GEM (Orth et al. 2010). The outputs of FBA assume steady state, which implies that the internal concentrations of molecules in the cell and uptake of nutrients and release of products remain constant with respect to time. As resulting FBA solution fluxes do not need to be unique (Mahadevan and Schilling 2003), ranges of flux values were explored using flux variability analysis (FVA; e.g. Kenefake et al. 2022). An FVA determines the range of possible fluxes through each metabolic reaction, potentially resulting in adjusted metabolite secretion profiles, while still allowing the model to achieve the defined objective of maximized microbial growth rate. In the present study, FVA was performed while retaining 100% of the biomass.

Increased H_2_ partial pressure inhibits H_2_ releasing pathways (Van Lingen et al. 2016), which was mimicked by applying a constraint on H_2_ secretion, herein. Therefore, upon performing FBAs for the above decribed medium compositions, another optimization was performed that used the initial medium composition and also included a constraint on H_2_ secretion. This constraint was applied by fixing the H_2_ secretion lower bound at -8.57 *g*_DW_^-1^ *h^−^*^1^ and using a stepwise approach for the H_2_ secretion upper bound that increased from -8.57 to 10.0 mmol *g*_DW_^-1^ *h^−^*^1^ in 60 steps. Throughout this range, negative flux values denote net H_2_ uptake and positive flux values denote net H_2_ secretion. The lower bound of this range corresponded to zero maximized growth and the upper bound corresponded the the first round number after the maximized growth rate did not further increased in response to relaxing the H_2_ secretion constraint. In addition, FVA was performed on the acetate, propionate and butyrate fluxes for all 60 increment steps values throughout the preset range of H_2_ secretion fluxes. This approach evaluated if the model would simulate the utilization of different pathways along uptake and secretion of H_2_ to reach maximum growth rate. All FBA model optimizations and FVA steps were performed in Python 3.12.3 using the COBRApy package (version 0.29.1; Ebrahim et al. 2013) and the Gurobi 12.0.3 solver. Finally, the Matplotlib and NumPy python packages were used for data processing and visualizing (Hunter 2007; Harris et al. 2020).

### 2.4 Metabolic pathway construction

Pathways producing acetate, propionate and butyrate were constructed using Escher Visualizations, which is a web application for building biological pathways (https://escher.readthedocs.io; King et al. 2015). The *X. ruminicola* genome-scale model .json file was uploaded to Escher Visualizations and building started with pyruvate as central metabolite. Pathways were further constructed by adding biochemical conversions for which non-zero fluxes were obtained in the various genome-scale model simulation outputs. Thereafter, pathways were redrawn in LATEX using the Tikz package for improved visualization.

## 3 Results

A first model of the *X. ruminicola* metabolism developed by automatic reconstruction using the publicly available genome sequence comprised 1211 metabolites, 1803 reactions and 621 genes. Using the initial medium (Islam et al. 2019), this first model did not predict any acetate or propionate secretion. Subsequent manual curation including deletion, modification, or addition of reactions (see git repository) resulted in the final model that comprised 1211 metabolites, 1794 reactions, and 621 genes. This model version predicted acetate and propionate secretion using the initial medium. The MEMOTE testing analysis (provided in repository) had an overall score of 88% based on presence and quality annotations for metabolites, reactions and genes. Despite a gene annotation score of only 33.3% and a relatively low charge balance (81.8%), the model had a high level of stoichiometric consistency (100.0%) and mass balance of the reactions (99.9%), giving rise to an overall consistency score of 94.7%. In addition, the unbounded flux in the default medium percentage was 81.5%, indicating that 18.5% of the reactions in the model carry unlimited fluxes. This curated model was then used for optimization. Sensitivity analysis indicated that increasing ATP for maintenance from 1.5 to 3.0 mmol ATP *g*_DW_^-1^ decreased the relative growth rate from 0.36 to 0.34 h*^−^*^1^ (Suppl. Fig. S1). This 6% decrease in growth rate across the physiological range of ATP required for maintenance suggested the selected biomass synthesis reaction has relatively moderate consequences for growth of *X. ruminicola*. Decreasing the contributions of nitrite and phosphate in the initial growth medium to zero decreased the maximum relative growth rate from 0.36 to 0.0 h*^−^*^1^ (Figure 1). This zero growth for media without nitrite and phosphate indicated these two metabolites are essential for the growth of *X. ruminicola*. In contrast, decreasing all amino acids, glucose, and all carbohydrates decreased the relative growth rate but did not completely block growth, indicating that these nutrients were not essential. Furthermore, the relative growth rate was not affected by decreasing urea to zero, indicating this nutrient is redundant when retaining all other nutrients in the growth medium.

**Fig. 1.**
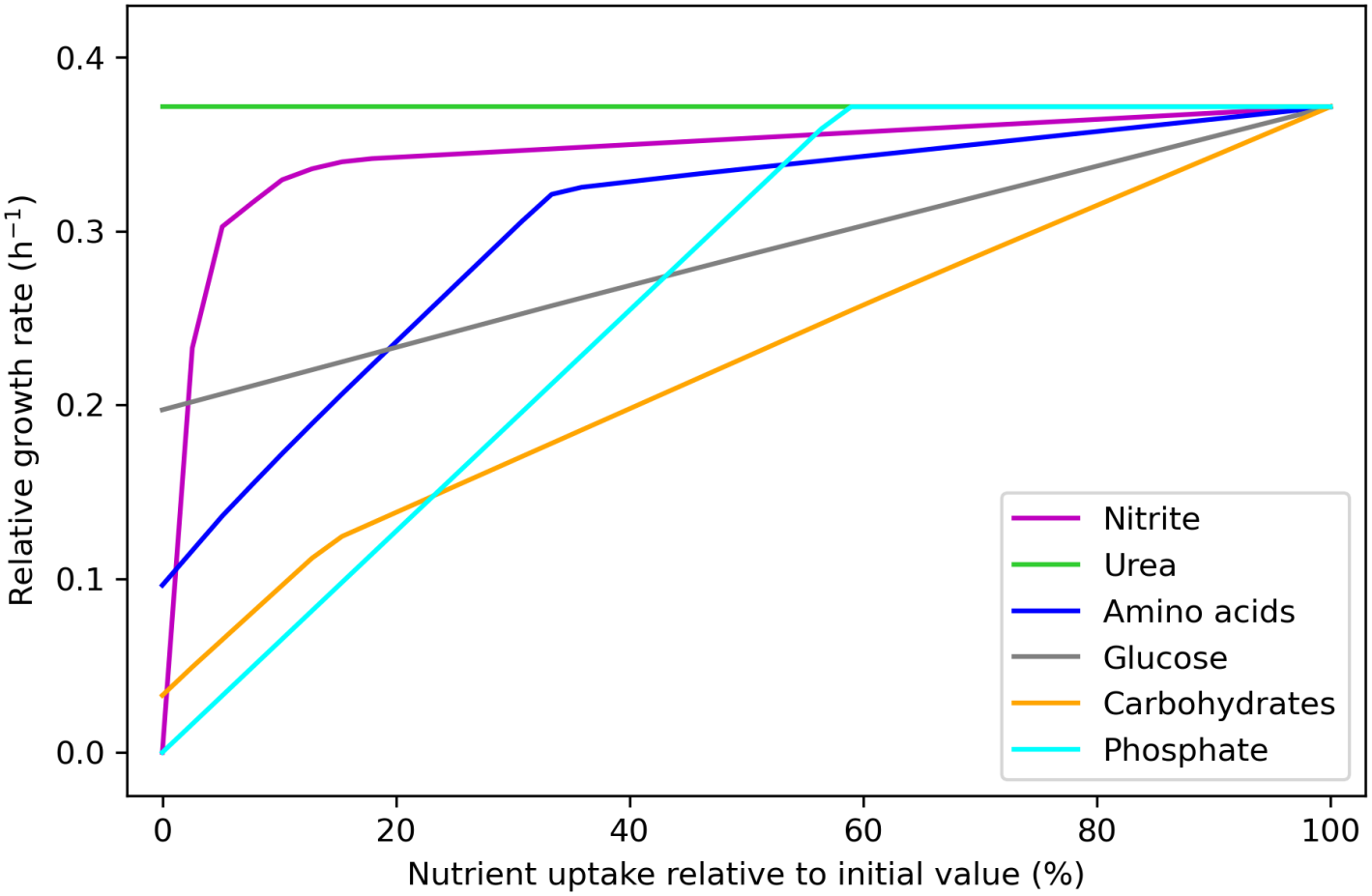
Optimized relative growth rates of *X. ruminicola* in response to nitrite, urea, all amino acids, glucose, all carbohydrates and phosphate at inclusion rates ranging from 0% to 100% of their initial substrate contribution to the growth medium.

### 3.1 Metabolite secretion in response to mixed carbohydrates and amino acids

Performing FBA when using the initial medium (CHO+AA) that had resulted in a relative growth rate of 0.36 h*^−^*^1^ indicated acetate, propionate and ammonia secretion fluxes were 13.8, 1.5 and 3.0 mmol *g*_DW_^-1^ *h^−^*^1^, respectively (Figure 2). FVA confirmed that the uncertainty margins of these fluxes were minimal. Compared to the initial CHO+AA medium, deleting both glutamine and glutamate (CHO+AA–Gln–Glu) or all amino acids (CHO) decreased acetate secretion and eliminated propionate secretion. The CHO+AA–Gln–Glu medium also decreased ammonia secretion, while the CHO medium without any amino acids even showed negative ammonia secretion, i.e. net uptake, and no propionate secretion. Compared to the CHO medium without amino acids, adding succinate substrate resulted in similar acetate secretion, ammonia uptake and growth, but gave rise to propionate secretion. The medium that contained glutamine as the only amino acid (CHO+Gln) had decreased acetate secretion, and the highest propionate and ammonia secretions relative to the initial medium. Deleting all carbohydrates, as represented by the AA and Ala+Gln media, most strongly decreased acetate secretion and microbial growth, while retaining propionate and ammonia secretions. Across the six growth media, acetate secretion was positively correlated to microbial growth, and propionate secretion was positively correlated to ammonia secretion. Replacing or deleting amino acids had a relatively minor effect on acetate secretion and microbial growth. Furthermore, the inclusion of one of glutamine and glutamate plus one of alanine and carbohydrates in growth media was essential for propionate production by *X. ruminicola*. Finally, performing FVA confirmed zero butyrate secretion for all the six media that evaluated the *X. ruminicola* metabolism in response to mixed carbohydrates and amino acid components.

**Fig. 2.**
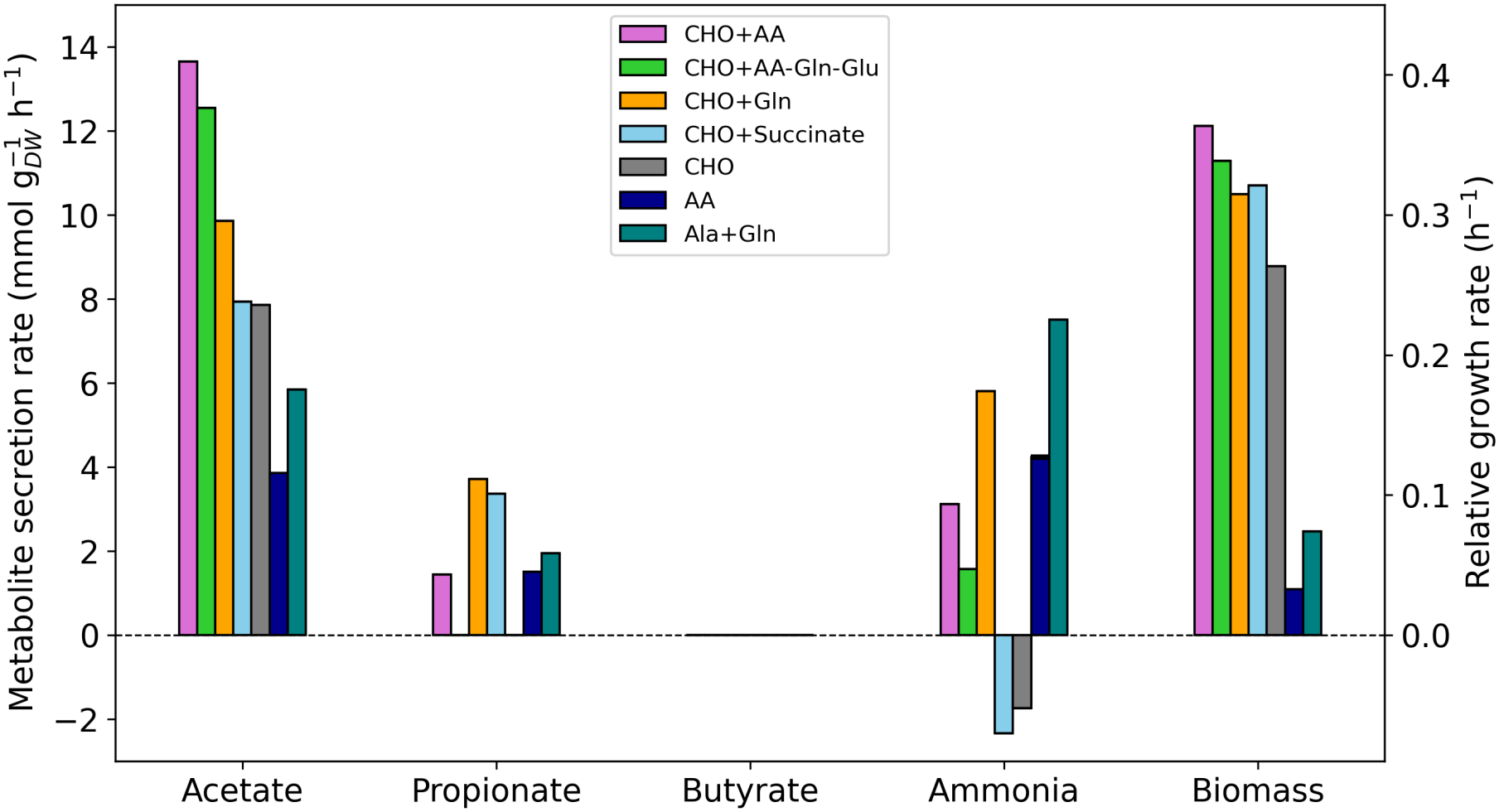
Short-chain fatty acid secretion, ammonia section and optimized relative growth of *X. ruminicola* for substrates that include carbohydrates and amino acids (CHO+AA), carbohydrates and all amino acids except Glutamine and Glutamate (CHO+AA-Gln-Glu), carbohydrates and Glutamine as the only amino acid (CHO+Gln), carbohydrates plus succinate without any amino acids (CHO+Succinate), carbohydrates without any amino acids (CHO), all amino acids but no carbohydrates (AA), and Alanine and Glutamine, but no other amino acids and no carbohydrates (Ala+Gln). Vertical bars quantify the uncertainty margin obtained through flux variability analysis. Zero uncertainty was obtained for metabolite secretion rates without vertical bar.

### 3.2 Metabolite secretion in response to single carbohydrate components

As observed for the growth media evaluating mixed carbohydrate versus amino acids, the growth media evaluating the effect of single carbohydrates showed acetate secretion and microbial growth were strongly correlated (Figure 3). These five medium compositions that also included all 17 amino acids indicated relatively similar propionate secretions, but no butyrate secretion. Furthermore, acetate secretion and microbial growth showed an inverse relationship to ammonia secretion. Xylose, glucose, arabinose, galactose and glucan media had increasingly large acetate secretions and microbial growths, with the xylose medium having the least acetate secretion and microbial growth and the largest ammonia secretion, indicating a low microbial growth efficiency. Model network inspection indicated xylose is only hydrolyzed and not further metabolized by *X. ruminicola*. Therefore, the xylose medium was effectively similar to the AA medium and should be considered the zero carbohydrate medium.

**Fig. 3.**
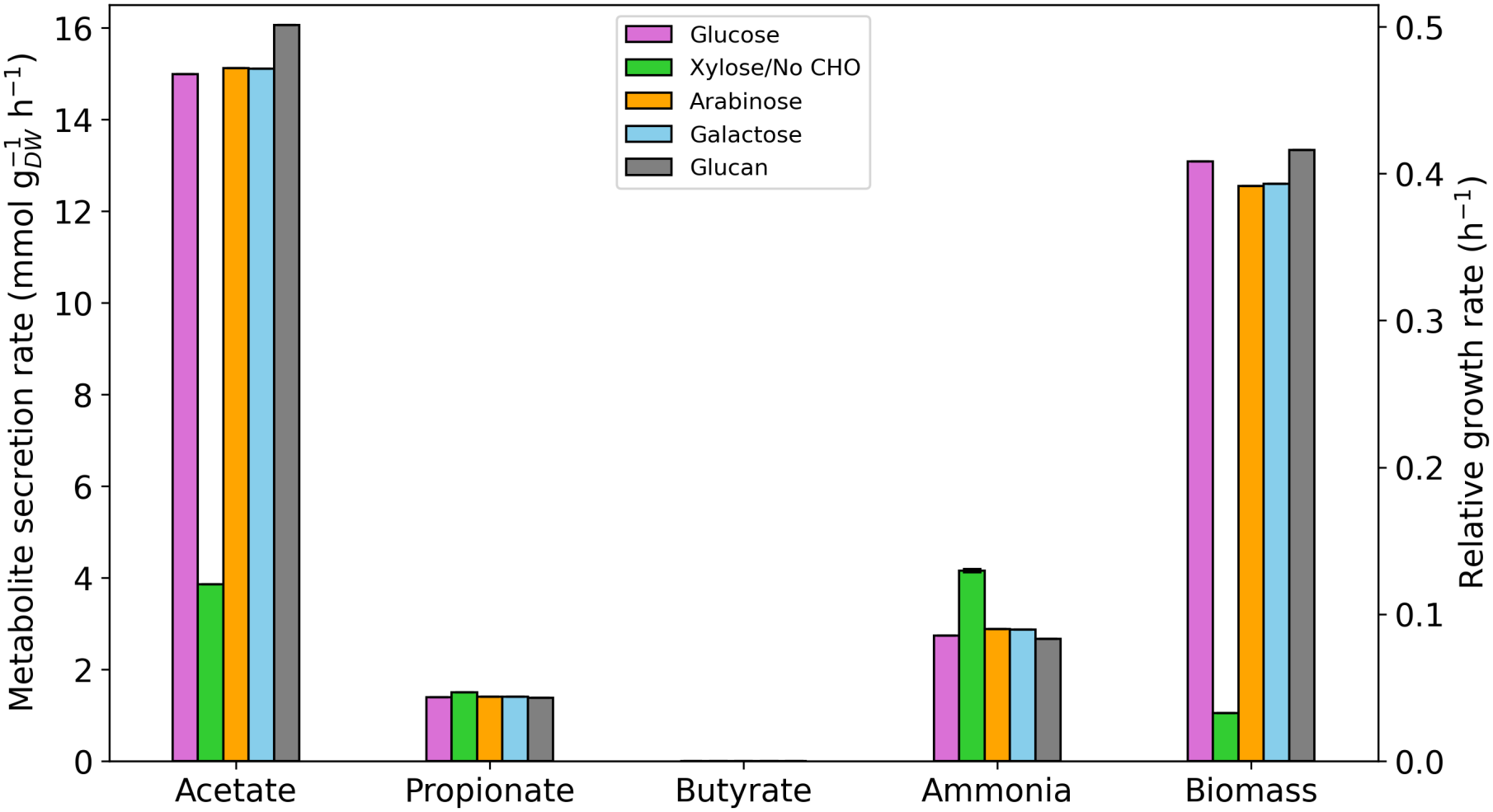
Acetate, propionate and butyrate secretion, and optimized relative growth of *X. ruminicola* for media with glucose, xylose/no carbohydrates, arabinose, galactose and glucan as the only carbohydrate substrate. Amino acids were included at their initial contribution to the growth medium. Vertical bars for acetate, propionate and butyrate secretion quantify the uncertainty margin obtained through flux variability analysis.

### 3.3 Short-chain fatty acid secretion in response to constrained H_2_ secretion

Imposing a H_2_ constraint by decreasing the H_2_ secretion flux from 10 to 9.23 mmol *g*_DW_^-1^ *h^−^*^1^ showed a maximized relative growth rate of 0.36 h*^−^*^1^ (Figure 4). A further decrease in H_2_ secretion from 9.23 to -7.5 mmol *g*_DW_^-1^ *h^−^*^1^, which switched net secretion to net uptake of H_2_, decreased the relative growth rate to 0.07 h*^−^*^1^. The positive end of the H_2_ secretion ranging from 1.2 to 10.0 mmol *g*_DW_^-1^ *h^−^*^1^ showed acetate secretion was correlated to microbial growth with both entities reaching a plateau for H_2_ secretion greater than 9.23 mmol *g*_DW_^-1^ *h^−^*^1^. At the expense of acetate secretion, butyrate secretion started when constraining H_2_ secretion to rates less than 8.8 mmol *g*_DW_^-1^ *h^−^*^1^. Butyrate secretion reached its maximum of 6 mmol *g*_DW_^-1^ *h^−^*^1^ at a H_2_ secretion rate of 1.3 mmol *g*_DW_^-1^ *h^−^*^1^. FBA and FVA indicated that further decreasing H_2_ secretion to -6.0 *g*_DW_^-1^ *h^−^*^1^ decreased butyrate secretion to zero. Moreover, propionate secretion only showed a minor increase with nearly zero FVA uncertainty margin when decreasing the H_2_ secretion rate from 10 to 1.2 mmol *g*_DW_^-1^ *h^−^*^1^. For H_2_ secretion rates less than 1.2 mmol *g*_DW_^-1^ *h^−^*^1^, at which no acetate secretion was predicted anymore, the FVA uncertainty margins of propionate secretion were non-zero for H_2_ secretion rates down to -6.0 mmol *g*_DW_^-1^ *h^−^*^1^. Mean propionate secretion rate was near constant around 1 mmol *g*_DW_^-1^ *h^−^*^1^ at this negative range of H_2_ secretion rates. At the lowest H_2_ secretion rates from -6.0 to -8.0 mmol *g*_DW_^-1^ *h^−^*^1^, mean propionate secretion and the associated uncertainty margins decreased to zero.

**Fig. 4.**
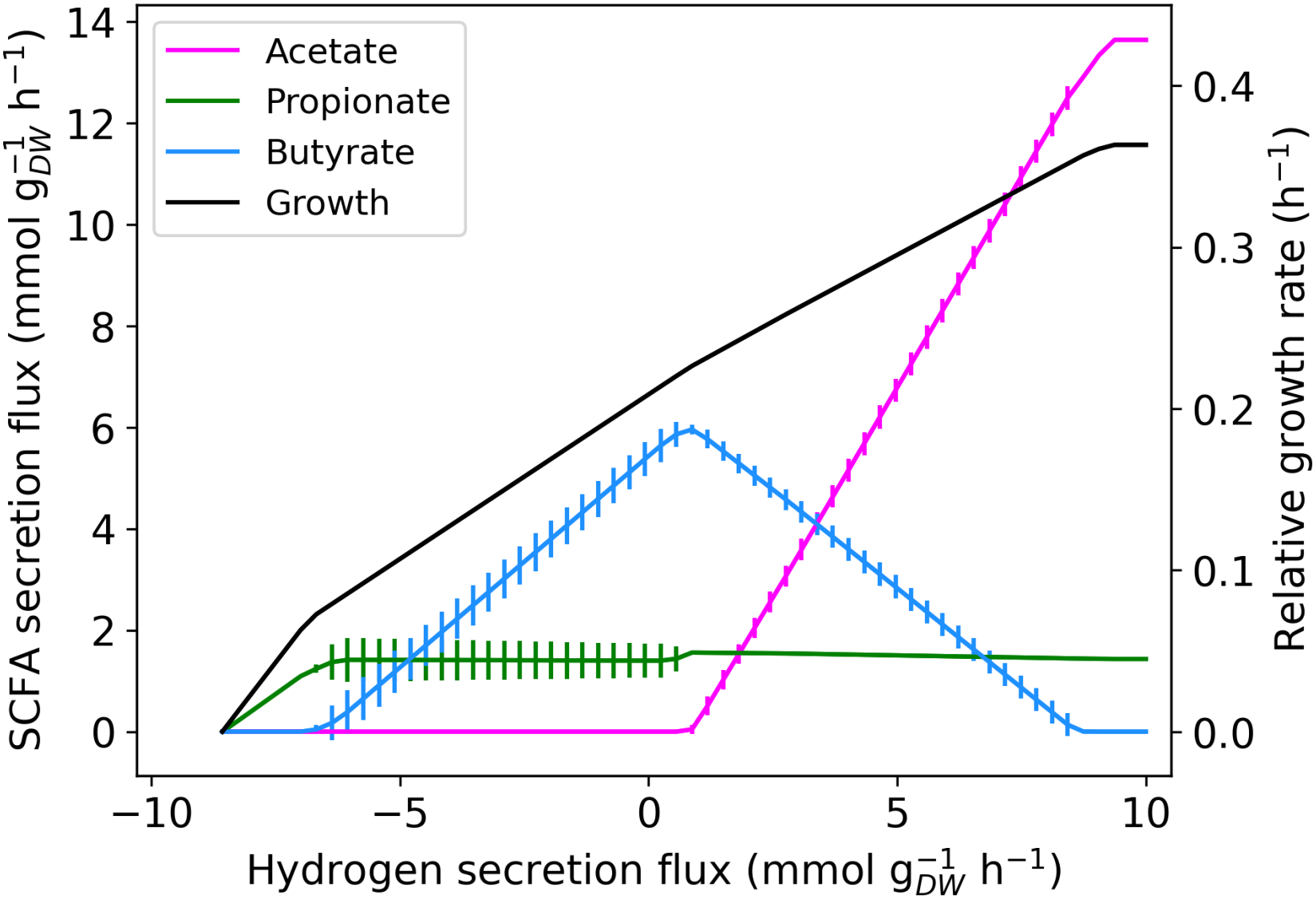
Short-chain fatty acid secretion, ammonia secretion and optimized relative growth of *X. ruminicola* in response to a varying H_2_ secretion constraint. The vertical bars represent uncertainty margins of SCFA secretion obtained by FVA. The used growth medium included mixed carbohydrates and 17 amino acids.

### 3.4 Metabolic pathways for acetate, butyrate and propionate production

The reconstructed *X. ruminicola* model describes the metabolism of carbohydrate fermentation yielding acetate, propionate and butyrate. Constrained H_2_ secretion shifted the metabolism from an acetate producing pathway to a butyrate producing pathway. In the acetate producing pathway, pyruvate was converted into acetyl-CoA by either pyruvate dehydrogenase (PDH) that released CO_2_ and utilized NAD^+^ as an electron acceptor, or pyruvate formate lyase (PFL) that released formate (Figure 5). Subsequently, acetyl-CoA was converted into acetate using two different metabolic routes. The first route included one thermodynamically reversible step catalyzed by the acetyl-CoA synthetase enzyme, which released one ATP equivalent and one coenzyme A equivalent. The second route included two steps of which the first converted acetyl-CoA into acetyl phosphate using the phosphotransferacetylase enzyme, while releasing an equivalent of coenzyme A. The second step of this second route used the acetate kinase enzyme to produce acetate and along with one ATP equivalent.

**Fig. 5.**
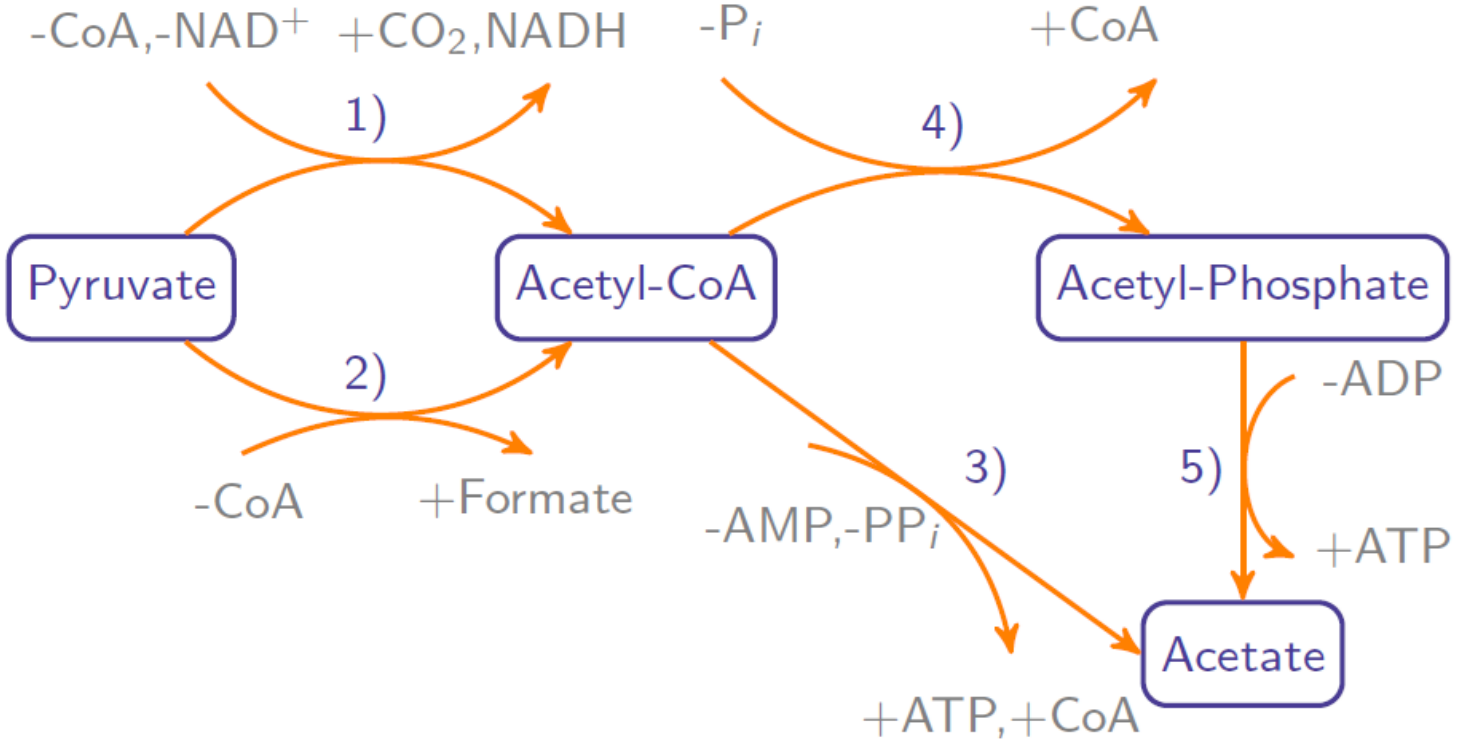
Proposed pyruvate to acetate metabolism using non-zero fluxes from flux-balance analysis without any H2 secretion constraint. The growth medium included mixed carbohydrates and amino acids. Utilized and generated cofactors and side products are presented in gray. Reaction numbers correspond to the following enzymes with abbreviation and ModelSEED reaction identifiers: 1) Pyruvate dehydrogenase (PDH; rxn00154_c0), 2) Pyruvate formate lyase (PFL; rxn00157_c0), 3) Acetyl-CoA synthetase (ACS; rxn00175_c0), 4) Phosphotransacetylase (PTAr; rxn00173_c0), 5) Acetate kinase (ACKr; rxn00225_c0).

In contrast to the acetate-producing pathway, the butyrate-producing pathway also used the pyruvate ferredoxin oxidoreductase enzyme to convert pyruvate into acetyl-CoA, in addition to pyruvate dehydrogenase and pyruvate formate lyase (Figure 6). From acetyl-CoA, the butyrate-producing pathway started with the coupling of two acetyl-CoA that generated acetoacetyl-CoA and released CoA using the acetyl-CoA C-acetyltransferase enzyme. Subsequently, acetoacetyl-CoA was reduced to 3-hydroxybutyryl-CoA by acetoacetyl-CoA reductase, for which NADPH served as an electron donor. The next step included the conversion of 3-hydroxybutyryl-CoA into crotonyl-CoA using the 3-hydroxybutyryl-CoA hydrolyase enzyme, after which acyl-CoA dehydrogenase catalyzed the next electron-accepting conversion generating butyryl-CoA, in which FADH_2_ served as an electron donor. The final two biochemical steps included butyryl phosphate production using the phosphate butyryltransferase enzyme that utilized an equivalent of phosphate and released one equivalent of CoA, and then butyrate production using the butyrate kinase enzyme that released one equivalent of ATP.

**Fig. 6.**
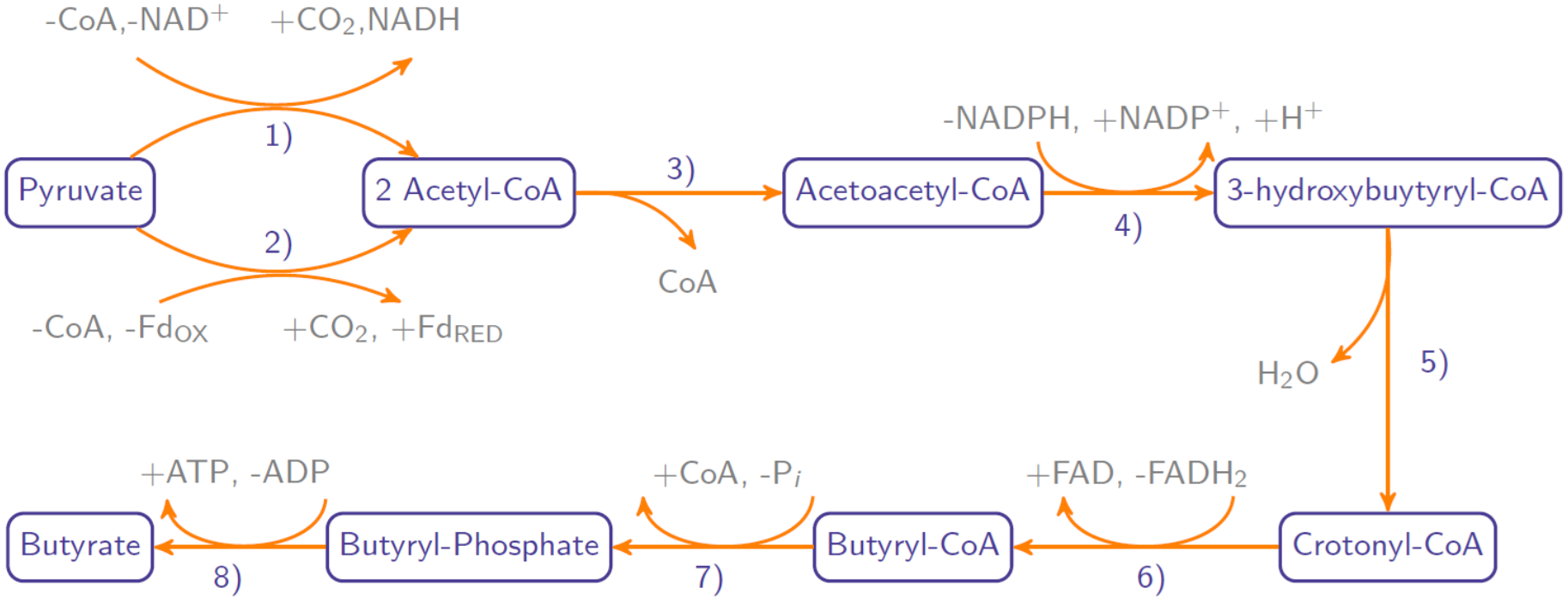
Proposed pyruvate to butyrate metabolism using non-zero fluxes from flux-balance analysis with H2 secretion constraint imposed. The growth medium included mixed carbohydrates and amino acids. Utilized and generated cofactors and side products are presented in gray. Reaction numbers correspond to the following enzymes with abbreviation and ModelSEED reaction identifiers: 1) Pyruvate dehydrogenase (PDH; rxn00154_c0), 2) Pyruvate ferredoxin oxidoreductase (POR_syn; rxn13974_c0), 3) Acetyl-CoA C-acetyltransferase (ACACT1r; rxn00178_c0), 4) Acetoacetyl-CoA reductase (AACOAR_syn; rxn03861_c0), 5) 3-hydroxybutyryl-CoA hydrolyase (HBCHLR; rxn02167_c0), 6) Acyl-CoA dehydrogenase (butyryl-CoA) (ACOAD1; rxn00868_c0), 7) Phosphate butyryltransferase (PBUTT; rxn00871_c0), 8) Butyrate kinase (BUTKr; rxn01236_c0).

Although the pathways producing acetate and butyrate were rather straightforward, the proposed propionate-producing pathway of biochemical conversions had a higher metabolic complexity and included several metabolic loops. Furthermore, acetate and butyrate production started with only pyruvate as central metabolite, whereas propionate production required glutamate or its precursor glutamine in addition to pyruvate precursors that included carbohydrates or specific amino acids such as alanine (Figure 7). The first step in the propionate-producing metabolism converting alanine into pyruvate was associated with the pyridoxal-5-phosphate conversion into pyridoxamine-5-phosphate catalyzed by the alanine transaminase enzyme. The metabolism further proceeded with the reduction of pyruvate into malate with NADPH as electron donor catalyzed by the malic enzyme. Subsequently, malate production enabled the occurrence of a metabolic loop starting with malate oxidation into oxaloacetate, which used NAD^+^ as electron donor and malate dehydrogenase as catalytic enzyme. This loop then converted oxalaoacetate into aspartate with the use of aspartate transaminase enzyme, followed by conversion into fumarate using the aspartase enzyme that also released an equivalent of NH_3_. Finally, the conversion of fumarate into malate by the fumarase enzyme completed the loop. The biochemical step converting oxaloacetate into aspartate also converted L-glutamate substrate into 2-oxoglutarate, which was part of the next metabolic loop in which 2-oxoglutarate was converted into D-glutamate by Pyridoxamine-phosphate transaminase, which regenerated pyridoxal-5-phosphate from pyridoxamine-5-phosphate. Besides L-glutamine, D-glutamate also produced L-glutamate through the glutamate racemase enzyme. From there on, 2-oxoglutarate was converted into succinic semi-aldehyde using the 2-oxoglutarate decarboxlyase enzyme, followed by conversion into succinyl-CoA catalyzed by succinyl-CoA reductase. Alternatively, 2-oxoglutarate dehydrogenase catalyzed direct conversion of 2-oxoglutarate into succinyl-CoA, although this step was considered thermodynamically reversible and FBA indicated this step could proceed in both directions. For the one- and two-step conversion from 2-oxoglutarate to succinyl-CoA, NAD^+^ or NADP^+^ were used as electron acceptor, respectively. The metabolic steps toward propionate production then continued with the conversion of succinyl-CoA into methylmalonyl-CoA catalyzed by methylmalonyl-CoA mutase and the ATP-releasing conversion to propionyl-CoA catalyzed by propionyl-CoA carboxylase. Subsequently, propionyl-CoA was converted into propionate using either a one-step or a two-step conversion. The one-step conversion was catalyzed by acetyl-CoA synthase and generated one equivalent of ATP, which was considered a thermodynamically reversible step. Alternatively, propionyl-CoA was converted into propionyl phosphate intermediate catalyzed by phosphate propionyltransferase, followed by conversion into propionate by the propionate kinase enzyme that also released one equivalent of ATP. Moreover, the metabolic pathway from succinate to propionate largely overlapped with the proposed reaction steps from succinyl-CoA to propionate. This pathway started with succinate transportation across the cell membrane and conversion to succinyl-CoA, which was coupled to propionyl-CoA transportation and conversion to propionate by propionyl-CoA:succinate CoA-transferase enzyme (PPCSCT; rxn09174_c0).

**Fig. 7.**
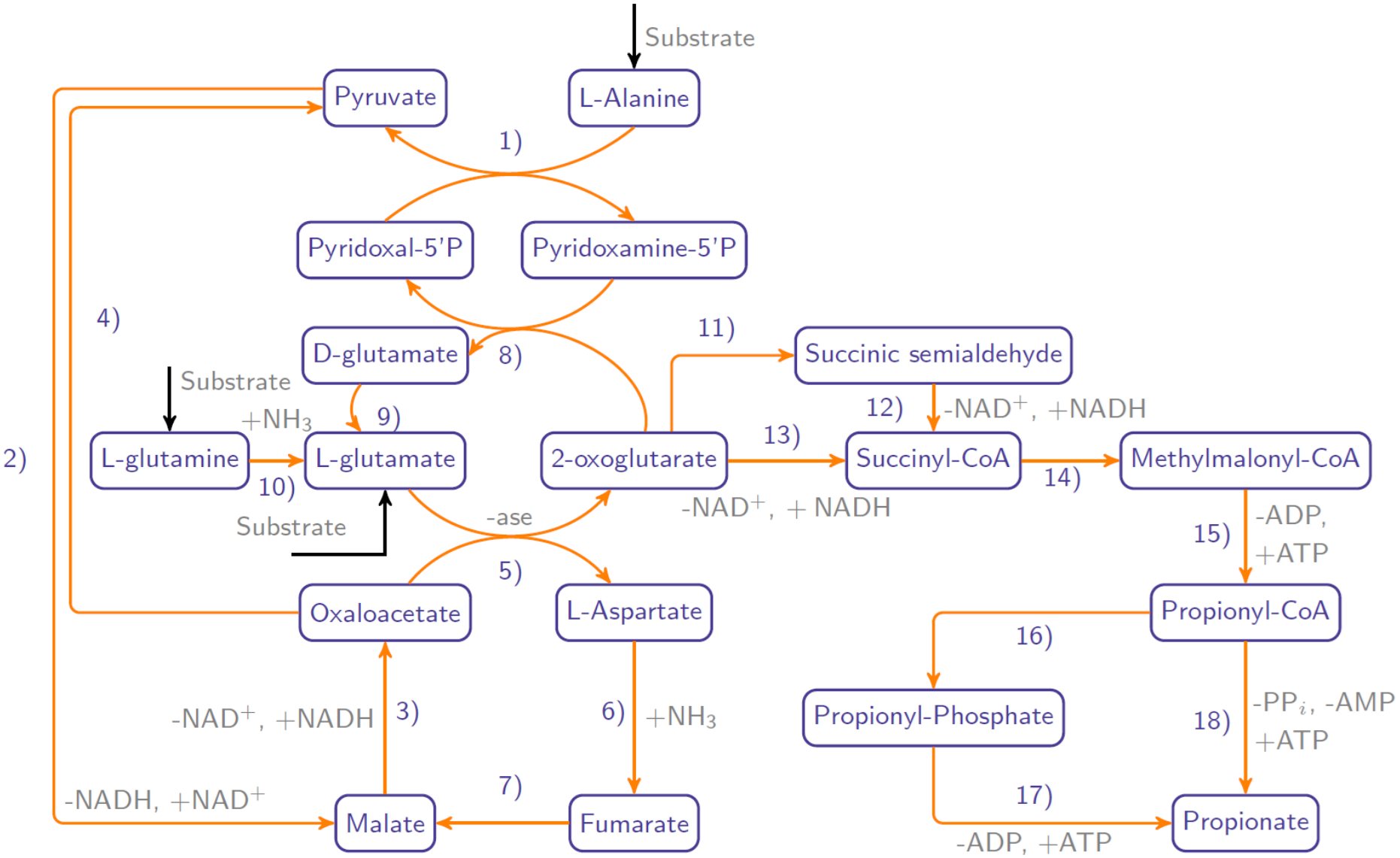
Proposed metabolism alanine and glutamine to propionate using non-zero fluxes from flux-balance analysis without any H2 secretion constraint. The growth medium included mixed carbohydrates and alanine and glutamine, but no other amino acids. Utilized and generated cofactors and side products are presented in gray. Reaction numbers correspond to the following enzymes with abbreviation and ModelSEED reaction identifiers: 1) Alanine transaminase (ALATA_L2; rxn08103_c0), 2) Malic enzyme (ME2; rxn00161_c0), 3) Malate dehydrogenase (MDH; rxn00248_c0), 4) Oxaloacetate decarboxylase sodium pump (OAADCS; rxn30509_c0), 5) Aspartate transaminase (ASPTA; rxn00260_c0), 6) L-aspartase (ASPT; rxn00347_c0), 7) Fumarase (FUM; rxn00799_c0), 8) Pyridoxamine-phosphate transaminase (P52O; rxn01154_c0), 9) Glutamate racemase (GLUR; rxn00193_c0), 10) L-Glutamine amidohydrolase (GLUN; rxn00189_c0), 11) 2 oxoglutarate decarboxylase (OXGDC; rxn00203_c0), 12) Succinyl-CoA reductase (NADPH) (SSCOARy; rxn16140_c0), 13) 2-Oxogluterate dehydrogenase (AKGDH; rxn08094_c0), 14) Methylmalonyl-CoA mutase (MMM; rxn00602_c0), 15) Propionyl-CoA carboxylase (PPCOAC; rxn01355_c0), 16) Phosphate propionyltransferase (PTA2; rxn00670_c0), 17) Propionate kinase (PPAKr; rxn00985_c0), 18) Acetyl-CoA synthase (ACS2; rxn00674_c0).

## 4 Discussion

### 4.1 General model reconstruction and simulations

The present modeling approach using a GEM of the predominant rumen bacterium *X. ruminicola* optimized microbial growth and simulated SCFA production using FBA. Although dynamic modeling approaches have been applied to assess the microbial contribution to rumen function in an integrated manner (e.g. Dijkstra et al. 2002; Van Lingen et al. 2019), performing FBA using a GEM to assess substrate degradation and end product formation represents a novel approach to understanding the contribution of *X. ruminicola* to the rumen microbial metabolism. To the authors’ knowledge, only a limited number of GEM studies (e.g. Islam et al. 2019) has been applied to understanding rumen microbial metabolism. Unlike dynamic models, which rely on equations describing biochemical conversions selected by the investigator, GEMs represent a metabolic networks reconstructed from genome annotations. This genome-based approach provides a more systematic representation of microbial metabolism, potentially reducing the bias associated with the selective inclusion of biochemical processes during dynamic model development.

The low score of gene annotation per database (33%) was expected, because there were almost no *X. ruminicola* genome annotations available in public databases recognized by MEMOTE. A limitation of the GEM is the lack of an organism-specific biomass composition and GAM/NGAM measurements. The model was able to predict growth on the established ruminal medium, so gap-filling was not required. Moreover, the metabolite connectivity was almost 100% in the MEMOTE testing results from Table 2; a lower percentage could suggest gaps in the model which could require gap-filling techniques (Lieven et al. 2020). The unbounded flux in the default medium percentage of 81.5% means that 18.5% of the reactions in the model can carry unlimited flux, which is unrealistic. The unbounded flux in some reactions can be improved by further manual curation of the model to find and solve problems, such as reaction directionality, missing cofactors and incorrect transport reactions (Thiele and Palsson 2010; Lieven et al. 2020).

Although a plethora of microbial species reside in the rumen, we broke down the microbial community to only one species for optimizing growth and investigating the metabolic physiology that controls acetate, propionate and butyrate production. *X. ruminicola* is a predominant ruminal bacteria that has the specific ability of producing all three of these SCFA and is therefore a well-suited species for this investigation revealing a piece of the physiological puzzle. Monoculture studies of *X. ruminicola* have been performed in the past in vitro. These studies focused on research questions that included growth rates and carbohydrates substrate preferences (Russell and Baldwin 1978), carbohydrate degrading abilities (Purushe et al. 2010), and peptidolytic activity and amino acid uptake (Wallace et al. 1997) of *X. ruminicola*. The present study evaluates microbial functions and phenotypes in response to minimal or defined media as also stated by (Van der Ark et al. 2017) and helps generating hypothesis regarding physiological features. This single species approach has a limited ability to evaluate cross-feeding, although succinate production and polysaccharide hydrolysis to monosaccharides or oligosaccharides may be employed by other species in ecological communities. In addition, future in vitro studies may be more targeted when preceded by in silico studies such as the present single-species genome-scale study pointing to glutamate and glutamine substrates essential for propionate production. Future approaches may also develop toward a more holistic picture of anaerobic physiology in the rumen by using community FBA (in silico; e.g. Esvap and Ulgen 2021; Scott Jr et al. 2023) or synthetic microbial communities (in vitro; e.g. Shetty et al. 2022) and build on the present study. Co-cultures or synthetic communities that include two or more other predominant ruminal species such as *Ruminococcus, Fibrobacter* and *Butyrivibrio*, or experiments using rumen fluid from donor animals could then additionally evaluate cross-feeding between species. Ultimately, a combined or sequential in silico + in vitro approach may reduce the need for in vivo experiments with live animals.

The first of the two physiological focal points of the present study deals with constrained H_2_ secretion controlling the metabolic shift from acetate to butyrate production during carbohydrate fermentation by *X. ruminicola*. It should be noted that H_2_ secretion constraints do not explicitly reproduce partial pressure of gas-phase H_2_ in the rumen headspace or its full thermodynamic effect on fermentation. Nevertheless, the applied range of H_2_ secretion rates may occur and be inversely related to thermodynamic inhibition of H_2_-secreting SCFA production in response to increased H_2_ partial pressure in the rumen headspace. The second physiological focal point deals with microbial growth of *X. ruminicola* in response to uptake of substrate medium components that include monosaccharides, polysaccharides, amino acids and succinate giving rise to the production of propionate and other metabolites. Although the various glycolytic carbohydrate substrates, viz. glucose, xylose, arabinose, galactose and glucan, were not converted into propionate without glutamine/glutamate or succinate, glycolysis converts all of these monosaccharides into pyruvate. For detailed glycolytic steps from monosaccharide substrate uptake to pyruvate production, we refer to Grüning et al. (2026). The two focal points of medium compositions and constraining H_2_ secretion, together, include pathways ending at acetate, propionate and butyrate production and starting or diverting at pyruvate, glutamine or glutamate, and succinate. Tracking these three major SCFA produced in response to substrate uptake and ruminal H_2_ partial pressure is relevant for the post-absorptive metabolism in ruminants, where SCFA are used as energy sources of which acetate and butyrate give rise to de novo lipogenesis and propionate to gluconeogenesis (Bergman 1990; Laliotis et al. 2010; Aschenbach et al. 2010). Furthermore, conditions that stimulate propionate- and butyrate-producing pathways in *Xylanibacter* yield less H_2_ than acetate-producing pathways, thereby taking away substrate for enteric CH_4_ production (Betancur-Murillo et al. 2022; He et al. 2026). Yet, the exact consequences for CH_4_ production and mitigation of greenhouse gas emissions from ruminants cannot be determined using the present single-species model.

### 4.2 Substrate utilization and microbial growth efficiency

*X. ruminicola* has not been considered a cellulolytic bacteria, but ferments a wide variety of carbohydrates including starch, hemicelluloses and pectin by glycoside hydrolases or carbohydrate-active enzymes (Purushe et al. 2010). In line with this variety of polysaccharides being fermented, we simulated substantial growth of *X. ruminicola* on the monosaccharides glucose, arabinose and galactose, and the glucan oligosaccharide. The limited growth simulated on xylose substrate aligns with previous in vitro experiments in which *X. ruminicola* had a substantially lower growth rate on xylose than on glucose and arabinose (Russell and Baldwin 1978; Matsui et al. 2000) or failed to ferment xylose (Avgustin et al. 1997). This occurrence that *X. ruminicola* grows on various monosaccharides, but not on xylose is observed for various *X. ruminicola* strains and points to potential validity of the present model reconstruction. Interestingly, a more recent study reported growth and fermentation of D-xylose by *Saccharomyces cerevisiae* expressing D-xylose isomerase originating from the bacterium *P. ruminicola* TC2-24 (Hector et al. 2013). Therefore, it would be worth exploring if different *X. ruminicola* strains differ in their ability to utilize xylose. Strain-specific effects on rumen fermentation have recently been reported for *Prevotella* strains RH14 and RH35 (He et al. 2026), although this study did not evaluate xylose substrate effects.

The initial medium applied in the present study contained multiple carbohydrates and 17 amino acids, which is a rich medium that may well represent the rumen environment, as also noted by (Islam et al. 2019). Nonetheless, minimal media are often used for both genome-scale metabolic model prediction and in vitro monocultures (Van der Ark et al. 2017). Removal of metabolites from a rich medium may identify if metabolites are essential and helps making careful comparisons between in silico and in vitro and understand differences between study outcomes. The present simulation study indicates that a more minimal medium including ammonia and only one of glucose, arabinose, galactose and glucan, but no amino acids, enables *X. ruminicola* to grow. Furthermore, as simulated for the CHO, CHO+Succinate and initial media, amino acids contribute to growth, but are not essential for growth. A previous in vitro approach confirmed *X. ruminicola* was able to grow on a medium only including glucose, ammonia and cysteine (Zhang et al. 2023). In a different in vitro experiment, *X. ruminicola* was able to grow on media including only ammonia or only peptides as nitrogen sources, but not on media including only amino acids as nitrogen sources (Kim et al. 2017). The latter observation may be in contrast with the present study in which growth was possible on amino acids, giving rise to ammonia secretion rather than uptake, possibly due to strain-specific effects in relation to model reconstruction. Furthermore, the higher microbial growth and lower ammonia secretion in response to carbohydrate sources that *X. ruminicola* could metabolize, suggests an inverse relationship between microbial growth and ammonia secretion. This relationship aligns with the commonly known feature of ammonia production being inversely proportional to the rate of carbohydrate uptake by mixed ruminal bacteria (Russell et al. 1983).

### 4.3 Propionate production in response to glutamate and succinate uptake

Previously, *X. ruminicola* has been reported as propionate-producing on a medium that included trypticase peptone as amino acid source (Strobel 1992) and peptidolytic by breaking down peptides to amino acids (Wallace et al. 1997; Avgustin et al. 1997) without references to specific pathways of amino acid fermentation. However, glutamate dehydrogenase activity converting glutamate into 2-oxoglutarate with no oxaloacetate conversion into aspartate in *X. ruminicola* has been reported within the context of ruminal nitrogen metabolism and the growth efficiency of succinate- and propionate-producing anaerobic bacteria (Wen and Morrison 1996). Glutamate fermentation along various pathways in anaerobic bacteria of the order Clostridiales and Fusobacteriales is well documented in the scientific literature. For example, glutamate is fermented to SCFA using the methyl-aspartate pathway or the hydroxyglutarate pathway (Buckel and Barker 1974; Buckel 2001). Besides acetate and butyrate produced from the methyl-aspartate pathway, propionate may be produced by a disproportionation step utilizing pyruvate along oxaloacetate, malate, fumarate and succinate, which is a cascade of biochemical steps that is different from the proposed glutamate to propionate fermentation pathway herein. The hydroxyglutarate pathway produces acetate and butyrate, but no propionate, yet includes the 2-oxoglutarate intermediate, which also appears in the proposed glutamate to propionate pathway. Although these two pathways are different from the proposed pathway, propionate is formed along glutamate, 2-oxoglutarate (also known as *α*-ketoglutarate), succinyl-CoA, methylmalonyl-CoA and propionyl-CoA in *Thermanaerovibrio acidaminovorans* (Plugge et al. 2001), which is of the order Synergistales. These latter metabolites precisely match the metabolic steps from glutamate to propionate proposed for *X. ruminicola*, which is of the order Bacteriodales, and specifically identify its metabolic ability. Overall, one or more biochemical reaction steps of the proposed glutamate to propionate pathway overlap with various previously reported pathways and include the 2-oxoglutarate key metabolite, whereas further experimental validation is required for the proposed metabolism from glutamate to propionate.

Ruminal propionate production often includes glucose utilization by bacteria such as *Bacteroides succinogenes*, *Ruminococcus flavefaciens* and *Bacteroides amylophilus* that release succinate, which is converted into propionate by bacteria such as *Succinomonas amylolytica* and *Succinivibrio dextrinosolvens* (Baldwin and Allison 1983). Propionate production simulated for the CHO+Succ medium places *X. ruminicola* in the group of bacteria that convert succinate into propionate. This decarboxylation of succinate and following steps have also been observed in *Selonomonas ruminantium* (Paynter and Elsden 1970), which produced significantly greater propionate in coculture with succinate-producing *B. succinogenes* than in monoculture (Scheifinger and Wolin 1973). In addition, a recent study showed succinate supplementation was associated with increased propionate concentration and coordinated changes in bacterial taxa and targeted metabolites related to propionate-associated metabolism in vitro (Ren et al. 2026). Although not part of the metabolism from glutamate to propionate, the propionyl-CoA carboxylase (PPCSCT)/propionyl-CoA:succinate CoA-transferase enzyme was used for propionate production from succinate. The identified intermediates that included succinyl-CoA, methylmalonyl-CoA and propionyl-CoA were previously reported for *B. fragilis* (Macy et al. 1978) and *Propionigenium modestum* (Hilpert et al. 1984). Moreover, this cascade of biochemical conversions has also been related to the methylasparate and disproportionation steps of glutamate where succinate and propionyl-CoA are converted into succinyl-CoA and propionate by (Buckel 2001). Furthermore, positive associations between succinate-producing *Succinivibrionaceae* and the amino-acid-fermenting *Acidaminococcus* were reported for ruminal contents collected across the globe (Henderson et al. 2015), which may indicate that amino-acid-fermenting bacteria may also employ subsets of their enzymes and catalyze shortened metabolic pathways such as the the conversion of succinate into propionate. Although *X. ruminicola*, previously classified as *Bacteriodes* and *Prevotella*, has been reported a succinate utilizer that releases propionate (Baldwin and Allison 1983), the propionate-producing pathways identified for *X. ruminicola* are relatively limited. Nonetheless, ferredoxin:NAD^+^ oxidoreductase activity was considered essential for propionate formation in *Prevotella* species grown on glucose and ammonia *in vitro* (Zhang et al. 2023). The present model did not predict any propionate production when using the CHO medium that only included carbohydrates and ammonia. It should be noted, though, that the reconstructed model did not include this allegedly essential ferredoxin:NAD^+^ oxidoreductase conversion, which may possibly explain the lack of propionate predicted in response to the CHO medium. Future investigations may elucidate the essential enzymes and biochemical steps required for converting glucose into propionate.

### 4.4 H_2_ controlled SCFA production and butyrate metabolism

Butyrate production rather than increased propionate production at the expense of acetate production by *X. ruminicola* at constrained H_2_ secretion may be in contrast to previous studies, although both propionate and butyrate production have been considered H_2_ sinks (Hegarty 1999). Ruminal butyrate production from glucose may be associated with greater H_2_ secretion than propionate production, but with lower H_2_ secretion than for acetate production (Ungerfeld 2020). Acetate and H_2_ secretion decrease with increased H_2_ partial pressure in the rumen through thermodynamically inhibited NADH oxidation (Van Lingen et al. 2016). The latter oxidation maintains the NAD^+^/NADH ratio that facilitates glycolysis and the pyruvate dehydrogenase and pyruvate ferredoxin oxidoreductase steps in the acetate and/or butyrate pathways. Rapidly fermentable carbohydrate substrates will contribute to increased H_2_ secretion and next increased H_2_ partial pressure in the rumen, but may not affect ruminal butyrate concentrations. Consequently, a shift from acetate toward propionate production was observed at a higher starch level for mixed ruminal microbes in vitro (Weimer et al. 2011). Propionate production secreting less or no H_2_ is thermodynamically favorable at increased H_2_ in the rumen (Janssen 2010). However, the proposed propionate-producing metabolism in *X. ruminicola* requiring glutamate or glutamine substrate indicated no net utilization of the NAD^+^/NADH electron carrier, whereas the proposed butyrate metabolism gives rise to the H_2_ utilizing reductions of NADP^+^ and FAD in the acetoacetyl-CoA reductase and butyryl-CoA dehydrogenase steps, respectively. The metabolism along acetoacetyl-CoA, 3-hydroxybutyryl-CoA, crotonyl-CoA and butyryl-CoA that includes these two electron transfer steps has been reported for rumen *Butyrivibio* species (Hackmann and Firkins 2015) and for species such as *Clostridium* for broader gut systems (Buckel 2021), with the phosphate butyryltransferase and butyrate kinase enzymes catalyzing the final two steps being found on the genome of *X. ruminicola* KHP1 (Mahoney-Kurpe et al. 2024). The electron transfer steps as proposed in the propionate- and butyrate-producing pathways of *X. ruminicola* make butyrate production a H_2_ sink and propionate production a pathway with no net secretion of H_2_. These H_2_ balances may explain why FBA simulated butyrate production rather than increased propionate production at constrained H_2_ secretion. Finally, multi-species approaches using experiments (Shetty et al. 2022) or community FBA (Esvap and Ulgen 2021; Scott Jr et al. 2023, 2026) may shed more light on H_2_ controlled propionate and butyrate production and next explore if the production of both SCFA occurs and could be considered H_2_ sinks in ecological environments. Future studies with succinate-producing species may evaluate if decreased H_2_ secretion stimulates succinate production, still giving rise to increased propionate production at increased H_2_ partial pressure.

## 5 Conclusion

The present study used a genome-scale metabolic model reconstruction of the rumen bacterium *X. ruminicola* to optimize microbial growth and perform FBA to evaluate the metabolic physiology of SCFA secretion in response to nutrient substrate uptake and constrained H_2_ secretion. Our approach broke down the microbial community to only one species for investigating the occurrence of acetate, propionate and butyrate production pathways. The *X. ruminicola* model simulated microbial growth and acetate and propionate secretion in response to a medium that included mixed carbohydrates and various amino acids. Nitrite and phosphate removal prevented microbial growth in the reconstructed model under the specified medium constraints. It requires further investigation if nitrite-dependent microbial growth is biologically genuine or model-specific. Substrate media including only glucose, arabinose, glucan and galactose as glycolytic carbohydrates contributed to relatively high microbial growth rates, whereas xylose did not contribute to microbial growth. Simulations using growth media that did not contain any amino acids predicted ammonia uptake instead of ammonia secretion, which was predicted for growth media that contained at least one amino acid. In addition, growth media in which none of the nutrients glutamine, glutamate and succinate were included did not give rise to any propionate production. Finally, constraining H_2_ secretion to zero stimulated butyrate secretion at the complete expense of acetate secretion, while propionate secretion was negligibly affected. Therefore, the model reconstruction indicates *X. ruminicola* does not convert glycolytic carbohydrates into propionate, but requires glutamine, glutamate or succinate for propionate production. Altogether, the present study demonstrates the potential of genome-scale metabolic modeling for improved understanding of rumen fermentation and highlights the contribution of *X. ruminicola* to the entire microbial metabolic system in the rumen.

## Data availability

Model versions, MEMOTE, Frog and MACAW reports are available at https://gitlab.com/wurssb/Modelling/xylanibacter_ruminicola/

## CRediT authorship contribution statement

SB: Investigation, Formal analysis, Visualization, Writing – original draft. WS: Investigation, Methodology, Supervision, Writing – review and editing. MSD: Investigation, Resources, Supervision, Writing – review and editing. HvL: Conceptualization, Investigation, Validation, Formal analysis, Visualization, Data curation, Methodology, Supervision, Writing – original draft, Writing – review and editing. All authors read and approved the final manuscript.

## Ethics declarations

No ethical approval or consent was required to perform the present in silico study.

## Conflicts of interest

There are no conflicts of interest to declare.

## Funding

No funding was received for this study.

## Acknowledgements

HvL acknowledges Dr Jennifer Ellis (University of Guelph) for useful discussions and for receiving time to finalize this study.

## Appendix A Supplementary Figure and Supplementary File

Supplementary Figure S1 - Relative growth rate of *X. ruminicola* in response to maintenance ATP requirements. Growth optimization was performed using the initial growth medium.

Supplementary File S1 - Uptake rates of nutrients (mol/g*_DW_* /h) for the growth medium compositions indicated in Table 1.

## Notes

### Competing Interest Statement

The authors have declared no competing interest.

