## Supplementary figures and images for "Model-predicted short-chain fatty acid production in response to medium composition and hydrogen availability in *Xylanibacter ruminicola*"

### Supplementary Figure 1

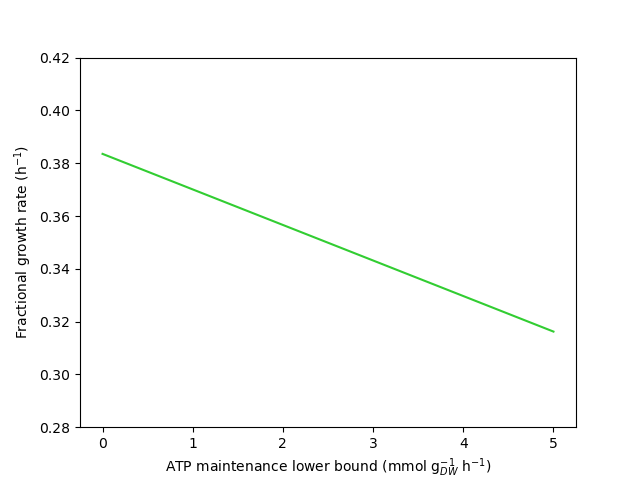
